# Low Lyve1+ and VEGFR3+ cell frequencies and altered lymphatic vessel morphology in visceral adipose tissue of patients with obesity

**DOI:** 10.64898/2026.12.09.771529

**Authors:** Patricia de Albuquerque Garcia Redondo, Cynthia Machado Cascabulho, Luize Gonçalves Lima, Fernanda de Mello e Souza Valente Gubert, Camila Zaverucha-do-Vale, Tatiana Pereira Pena Dutra, Waldemir Fernandes De Souza, Antonio Augusto Peixoto De Souza, Marilena Loizidou, Cristina Maeda Takyia, José Andres Morgado-Diaz, Radovan Borojevic

## Abstract

**Purpose:** Lymphatic dysfunction is increasingly implicated in obesity and insulin resistance, yet the lymphatic vasculature of human adipose tissue remains poorly characterised. In this study, we aimed to investigate its structure and lymphatic endothelial cells in subcutaneous (S-) and visceral adipose tissue (VAT) in obesity.

**Methods:** In this cross-sectional study, SAT and VAT samples from patients with and without obesity were analysed by confocal microscopy, immunohistochemistry and flow cytometry to assess the lymphatic endothelial cell markers VEGFR3 and Lyve1. Expression of the lymphangiogenic factor VEGF-C was investigated by immunoblotting.

**Results:** Several parameters related to lymphatic vascular perfusion and lymphangiogenesis — among them branching index, lymphatic vessel area and number of blunt-ended vessels — were decreased in the VAT of patients with obesity, whereas lacunarity was higher, and vessel calibre shifted markedly towards smaller classes. Immunophenotypic characterisation of the stromal-vascular fraction revealed reduced frequencies of Lyve1+ and VEGFR3+ cells, including their CD45− fractions, in obesity. Tissue VEGF-C did not differ among groups.

**Conclusions:** Our data show, for the first time, that human omental VAT — whose greater relative expansion is associated with metabolic syndrome — exhibits lymphatic vascular rarefaction and alterations compatible with lymphatic vascular dysfunction in obesity, alongside reduced frequencies of cells with a lymphatic endothelial phenotype.

## Introduction

According to the most recent global estimates, the number of people living with obesity surpassed one billion in 2022, with adult obesity rates having more than doubled in women and nearly tripled in men since 1990 (1) — a mark previously projected for 2030 (2). Beyond the associated health risks, the economic burden of obesity comorbidities such as type 2 diabetes, cardiovascular disease and cancer continues to rise (3): the impact of overweight and obesity was estimated at 2.19% of global GDP in 2019 and is projected to reach 3.29% by 2060 (4).

The adipose tissue (AT), long regarded mostly as an energy storage depot, is now recognised as the largest endocrine organ in the human body, playing a central role in metabolic control through the secretion of hormones, cytokines and growth factors (5) including pro-angiogenic mediators such as vascular endothelial growth factor (VEGF)-A. The vascular remodelling of the AT during expansion has emerged as a determinant of metabolic health (6,7).

Connections between the AT and the lymphatic circulation gained momentum after the pioneering work of Harvey and colleagues (8), who suggested a causal link between lymphatic dysfunction and obesity, later confirmed by the rescue of obesity upon restoration of lymphatic function in Prox1-haploinsufficient mice (9,10). More recently, obesity was shown to be associated with profound structural and functional impairment of mesenteric collecting lymphatics in mice and humans (11). Our previous work (12) was the first to properly demonstrate the lymphatic vasculature within the human AT parenchyma. Still, to our knowledge, no group has reported structural alterations of the lymphatic network within human AT depots in obesity so far.

In this study, we have investigated the lymphatic vasculature of the visceral (-V) and subcutaneous (-S) adipose tissue in obesity. We have compared lymphatic vessels from VAT and SAT from patients with obesity against control patients using vascular endothelial markers for phenotypic characterisation and for quantification of cell populations in the stromal vascular fraction (SVF) of AT. We have also investigated the expression of the lymphangiogenic factor VEGF-C in both groups. Here, we show for the first time the existence of vascular lymphatic alterations within the omental VAT parenchyma of patients with obesity.

## Methods

### Patients and Samples

This was an observational, cross-sectional study comparing subcutaneous (SAT) and visceral (VAT) adipose tissue samples from patients with and without obesity undergoing elective surgery at the Hospital Universitário Clementino Fraga Filho (HUCFF), Federal University of Rio de Janeiro, after written informed consent. The study was approved by the HUCFF Research Ethics Committee (CAAE 36864514.8.0000.5257) and conducted in accordance with the Declaration of Helsinki. Samples were collected by convenience between 2012 and 2015, and patients were classified by BMI according to WHO criteria.

SAT and VAT samples were obtained from patients with obesity undergoing bariatric surgery and from control patients undergoing abdominal hernia repair. VAT was collected from the omentum only when the surgical approach involved access to this depot of visceral fat. Inclusion criteria were BMI below 30 kg/m² with abdominal hernia repair (control group), and BMI above 35 kg/m² with bariatric surgery (obesity group). Exclusion criteria are detailed in Online Resource. The control group comprised patients with normal weight or overweight, owing to the scarcity of eligible surgical patients without overweight. The obesity group was restricted to class II–III obesity (BMI above 35 kg/m²). The resulting interval between groups (BMI 30–35 kg/m²) was intentional, providing a clear separation and minimising phenotypic overlap between groups.

### Adipose tissue cell isolation

SAT and VAT fragments were enzymatically digested using a modified protocol described previously (13) to obtain a cell suspension.

### Antibodies

The antibodies used to characterise adipose tissue cell populations are listed in Tables S1-S4 (Online Resource). Markers of lymphatic vessels (VEGFR-3 and Lyve1), blood vascular endothelium (CD31 and CD34), pericytes (CD146) and haematopoietic cells (CD45) were used. Anti-podoplanin antibody was used to confirm the lymphatic nature of vessels in positive inner controls (adjacent dermis from SAT samples). Cell suspensions were immediately immunophenotyped as previously described (14).

### Immunofluorescence and confocal microscopy

Tissue samples were fixed in 4% buffered paraformaldehyde for 2 h and processed for whole-mount immunofluorescence (15). Fragments of approximately 9 mm² were blocked and incubated with the primary and secondary antibodies listed in Table S1, together with the nuclear marker TO-PRO (Invitrogen, USA), mounted and examined on an LSM Meta confocal microscope (Carl Zeiss, Germany).

### Morphometry

Serial optical sections spanning 20–300 µm in the z-axis were acquired by confocal microscopy to evaluate lymphatic vessel morphology in the VAT of patients with and without obesity. Tiled montages covering at least 5 mm², generated from three-dimensional reconstructions of 58 µm z-thickness were projected onto a single plane and used for group comparisons. AngioTool (National Institutes of Health, USA, version 0.6) was used for morphometric analysis, adapting a previously described protocol (16). The measured parameters were: i) explant area covered by lymphatic vessels; ii) total number of junctions (vessel bifurcation); iii) branching index (junctions/mm2) related to (lymph)angiogenic activity; iv) total vessel length; v) lacunarity, which evaluates vessel uniformity by fluorescence distribution and intensity variation; and vi) number of blunt or open ends. Figure S1A-B shows the readout of AngioTool as an example.

Statistical analysis was compared between groups with the Mann-Whitney test (GraphPad Prism 11.1). The same projections were used to measure the five largest-calibre vessels per sample at their widest point and assigning each to one of three calibre classes (0–30, 31–100 and >100 µm). The percentage of vessels in each class was calculated per patient.

### Tissue protein extraction, SDS-PAGE and Immunoblotting

Adipose tissue proteins were extracted in RIPA buffer with protease inhibitors and quantified by BCA assay. Thirty micrograms of protein per sample were separated by SDS-PAGE on 10% gels, transferred to nitrocellulose membranes and probed with anti-VEGF-C (R&D Systems, USA) and anti-GAPDH (Invitrogen, USA) antibodies, followed by the corresponding secondary antibodies (Table S4) and chemiluminescent detection (ECL, Amersham Biosciences GE, USA). Band densitometry was performed in LabWorks 4.6, with GAPDH as loading control.

### Histology and immunohistochemistry

Samples fixed for 48 h in 10% buffered formalin were processed for paraffin embedding. Sections of 3–5 µm were stained with haematoxylin and eosin or submitted to immunohistochemistry with anti-VEGF-C, anti-Lyve1 or anti-VEGFR-3 antibodies (all 1:40; R&D Systems, USA), using heat-induced antigen retrieval in citrate buffer, the LSAB biotin–streptavidin–peroxidase detection system (Dako, USA) and DAB development, followed by haematoxylin counterstaining. Slides were analysed on a Nikon Eclipse E400 microscope.

### Flow cytometry

To quantify and further characterise the Lyve1+ and VEGFR3+ cell populations of adipose tissue, the SVF derived from SAT and VAT of patients with and without obesity was analysed by flow cytometry. The gating strategy is illustrated in Fig. S2. Non-viable (7-AAD+) cells were excluded whenever possible and viable cells were selected by size and granularity profiles.

### Statistical analysis

Statistical analyses were performed in GraphPad Prism 11.1 (GraphPad Software, USA). Clinical data were summarised as medians and compared with Student’s t test. Morphometric parameters were compared between control and obesity VAT with unpaired t tests, and the median lymphatic vessel calibre class per patient with the Mann-Whitney test (exact p value). Flow cytometry and VEGF-C densitometry data from the four experimental groups were compared by one-way ANOVA followed by Tukey’s multiple comparisons test. Differences were considered significant at p<0.05.

### Use of artificial intelligence

During the preparation of this manuscript, the authors used a large language model (Claude, Anthropic) to assist with language editing and translation and for reference formatting. The tool was not used to generate scientific content, data or conclusions. All output was reviewed, edited and approved by the authors, who take full responsibility for the content of this publication.

## Results

### Patients

Patients’ main clinical features are summarised in Table 1. Samples from 31 patients were obtained: 15 with normal or overweight BMI (control group) and 16 with class II or III obesity, of whom 11 presented with metabolic syndrome (obesity group). Mean BMI was 25.41 in the control group and 42.15 in the obesity group (p< 0.0001). Both groups comprised mostly female patients of similar age (41 vs 39 years). Due to sample volume and logistics, not all the experiments could be performed on all samples.

**Table 1.**
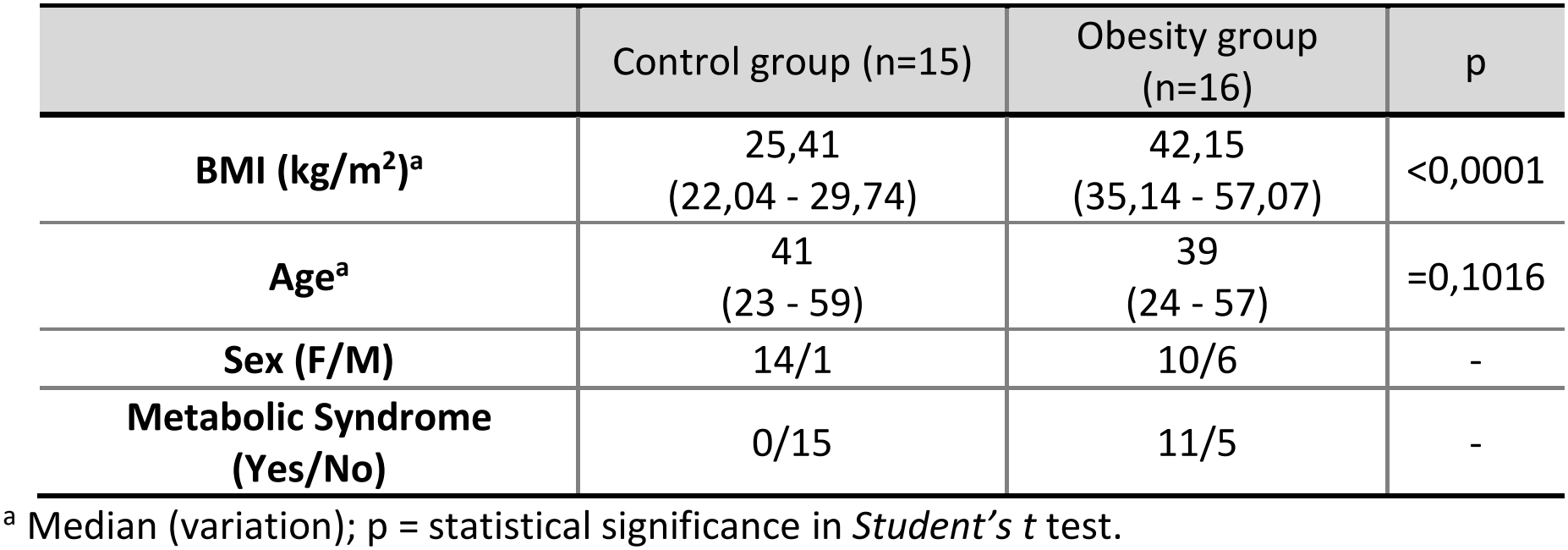
Clinical data of subjects analysed in the present study.

### Lyve1+ or VEGFR3+ lymphatic vessels were not found in the SAT from patients with obesity

In our previous work, Lyve1+ or VEGFR3+ lymphatic vessels were rarely found in the SAT of subjects without obesity (12). In the current study, despite thorough observation of 10 control and 7 obesity samples, scarce lymphatic vessels were found in only 3 patients from the control group. Notably, all 17 SAT samples had positive lymphatic vessels in the adjacent dermis, which served as a positive internal control, as seen in our previous work. Conversely, lymphatic vasculature was consistently found within the VAT, in association with refringent structures evocative of connective tissue.

### The VAT of patients with obesity presents vascular lymphatic rarefaction

Several morphological alterations were observed in the lymphatic vascular network of the VAT in obesity, including vessel rarefaction and calibre changes. Control patients presented homogeneous vessel distribution and perfusion patterns (Fig. 1A), whilst in patients with obesity larger-calibre vessels were rare and small-calibre vessels were observed (Fig. 1B). The Lyve1+ single cells seen in Figure 1B did not form a vascular continuum and were CD45+, confirming a haematopoietic rather than vascular origin (12).

**Figure 1.**
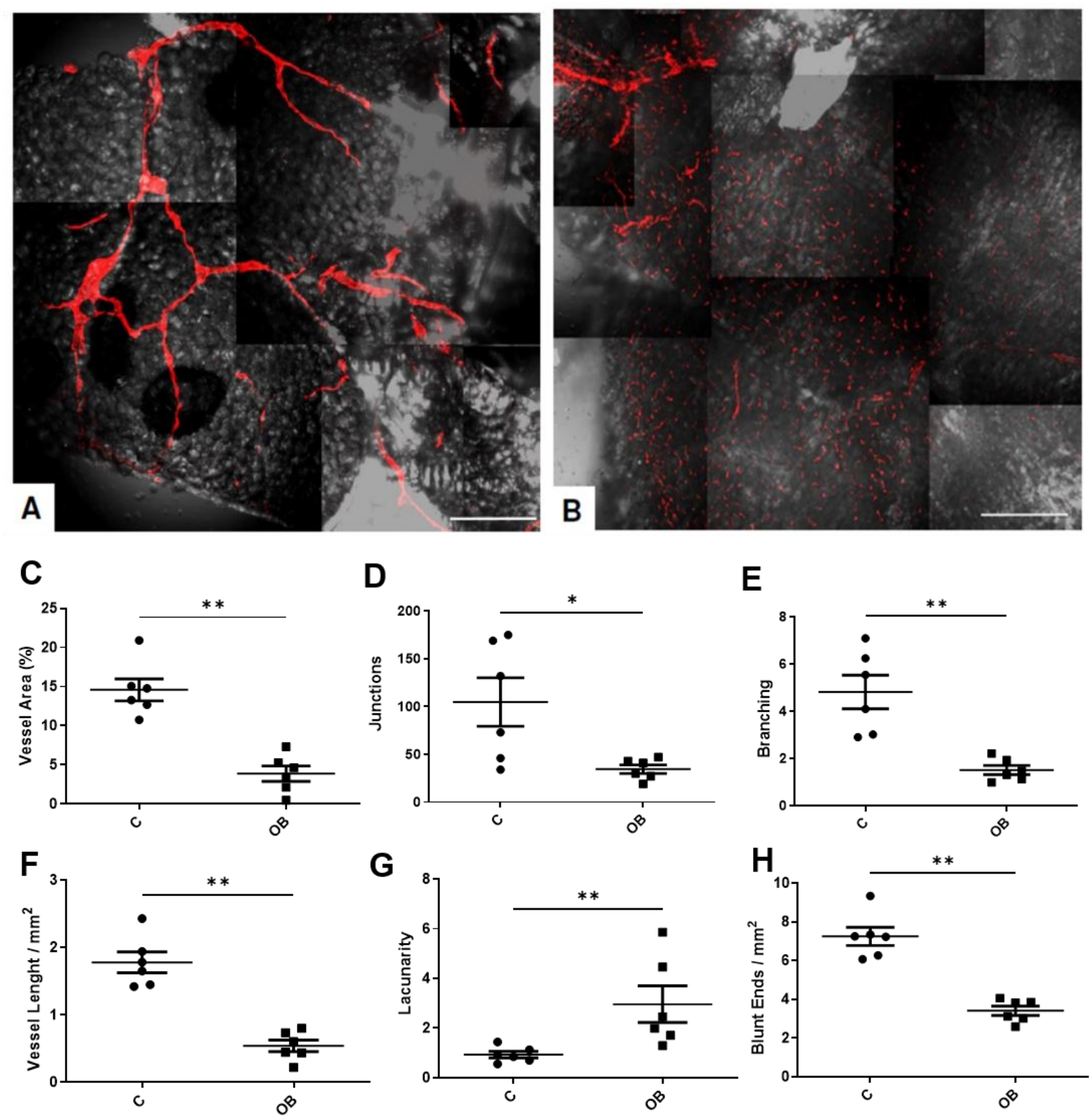
Lymphatic vascular network alterations in visceral adipose tissue in obesity. Three-dimensional reconstructions of VAT from a control patient (A) and a patient with obesity (B). Serial optical sections acquired by confocal microscopy were projected onto a single plane, and tiled montages covering at least 5 mm² were assembled. Note the rarefaction of medium- and large-calibre Lyve1+ lymphatic vessels (red), located mainly between lobules (brightfield), in the VAT of patients with obesity. Small-calibre vessels are distributed throughout the tissue. Representative images from 6 control patients and 6 patients with obesity. Scale bar = 500 µm. (C–H) Graphical representation of the morphometric parameters in the control (C) and obesity (OB) groups. Vessel area/explant area (C). Total number of junctions, or bifurcation points (D), and number of junctions/mm², or branching index (E). Total vessel length/explant area (F). Lacunarity, reflecting the variation in vessel uniformity (G). Number of open and blunt vessel ends/explant area (H). Bars indicate mean ± standard deviation; *p<0.05; **p<0.01 (unpaired t test).

Aiming to quantify and compare these alterations, areas of at least 5 mm2 obtained from 3D projections of 58 µm from 6 VAT samples of each group were analysed with the open software Angiotool (16), measuring the morphometric parameters described in Methods (Figs. S1A–B).

The percentage of area covered by lymphatic vessels (Fig 1C), total vessel length normalised by the explant area (Fig 1F), number of blunt ends (Fig 1H) – here taken as a proxy of initial lymphatics, number of junctions (Fig 1D), branching index (Fig 1E) - considered a measure of angiogenic activity in blood vessels (16), here taken as a proxy of lymphangiogenic activity, were all significantly lower in patients with obesity. Correspondingly, lacunarity, reflecting variation in vessel uniformity, was significantly higher in obesity (Fig 1G). Exact measures and p values can be found in Table 2.

**Table 2.** Lymph vessel morphometry in the VAT of patients with and without obesity.

| Parameters | Control (n=6) | Obesity (n=6) | p |
|---|---|---|---|
| **Area (vessel/explant)** | 14,58 ± 1,41 | 3,87 ± 0,98 | 0,0022 |
| **Vessel length/mm<sup>2</sup>** | 1,78 ± 0,15 | 0,54 ± 0,01 | 0,0022 |
| **Number of junctions** | 104,8 ± 25,34 | 34,5 ± 4,42 | 0,0260 |
| **Branching (Junctions/mm<sup>2</sup>)** | 4,82 ± 0,71 | 1,51 ± 0,19 | 0,0022 |
| **Lacunarity** | 0,93 ± 0,13 | 2,96 ± 0,73 | 0,0043 |
| **Blunt ends/mm<sup>2</sup>** | 7,25 ± 0,47 | 3,41 ± 0,24 | 0,0022 |

<sup>a</sup> Median ± standard deviation; n = number of patients p = statistical significance

### Lymphatic vessel calibre alterations in the VAT of patients with obesity

The calibre distribution of lymphatic vessels also differed markedly between groups. Whilst the 6 control patients presented a homogeneous calibre distribution (Fig. 2A), in 6 of 7 patients with obesity most lymphatic vessels were of reduced calibre (Fig. 2C–E), such as depicted in Figure 1. The seventh patient presented a qualitatively distinct phenotype, unlike that of any other patient in either group: most VAT lymphatic vessels were enlarged (>200 µm; Fig. B), well beyond the range observed in controls, in whom vessels rarely exceeded 120 µm. This patient is therefore described separately and was not pooled in the group-level analyses. Moreover, in 2 of the 6 remaining patients, despite overall lymphatic rarefaction and a predominance of small-calibre vessels, focal regions with enlarged lymphatic vessels were observed, revealing further structural irregularity of the VAT lymphatic network in obesity.

**Figure 2.**
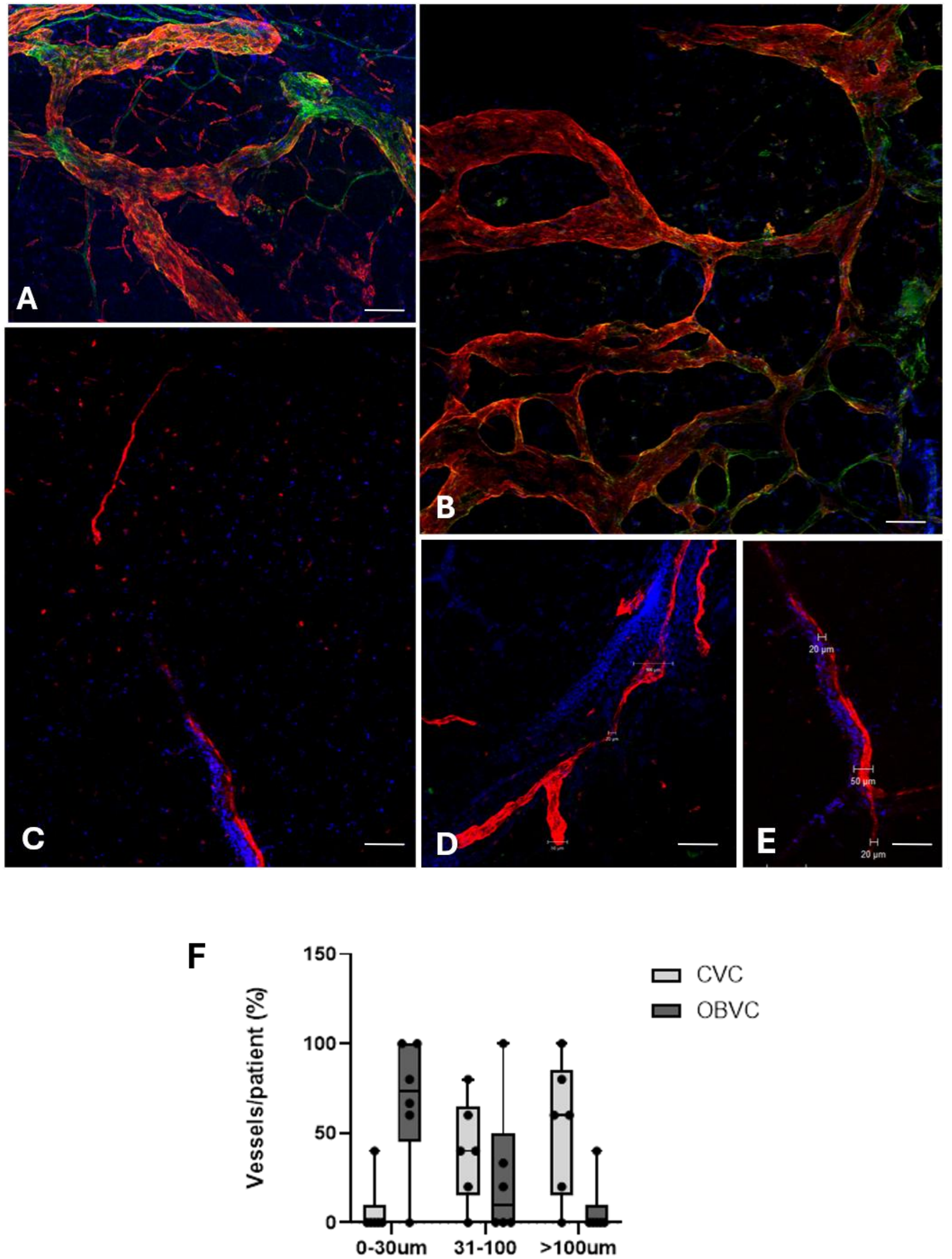
Lymphatic vessel calibre alterations in the visceral adipose tissue of patients with obesity. Three-dimensional reconstructions of VAT from a control patient (A) and from patients with obesity (B–E). Projections of serial optical sections acquired by confocal microscopy, spanning 20 to 300 µm in the z-axis, were assembled. Lymphatic vessels are identified as CD31+ (green, used in patients A and B) and Lyve1+ (red), and blood vessels as CD31+Lyve1−. (A) Representative image of the 6 control patients, showing a conspicuous blunt-ended capillary. (B) Lymphatic vessels of markedly larger diameter than in controls in 1 patient with obesity, suggesting extensive lymphatic dilation; this patient is described separately in the text. (C–E) Lymphatic vessels of smaller calibre in 3 different patients with obesity. Representative images of the 6 patients analysed. Nuclei stained with TO-PRO (blue). Scale bars = 100 µm. (F) Quantification of vessel calibre: the five largest-calibre lymphatic vessels per VAT whole mount, measured at their widest point, were assigned to three calibre classes (0–30, 31–100 and >100 µm). Box-and-whisker plots show the percentage of vessels per patient in each class (boxes, interquartile range; line, median; whiskers, range; circles, individual patients; n=6 per group). The median calibre class per patient was lower in patients with obesity (Mann-Whitney test, exact p=0.0065).

To quantify the reduction in vessel calibre, the five largest-calibre lymphatic vessels per VAT were measured at their widest point and assigned to three calibre classes (0–30, 31–100 and >100 µm). The distribution shifted markedly with obesity: in control VAT most vessels fell in the largest class (median 60% of vessels per patient in the >100 µm class), whereas in obesity most vessels fell in the smallest class (median 73% in the 0–30 µm class, versus 0% in controls). Suitably, the median calibre class per patient was significantly lower in obesity (median class 1 versus 3; Mann-Whitney test, U=1, exact p=0.0065; n=6 per group; Fig. 2F). In three of six patients with obesity, fewer than five measurable vessels could be identified.

### Low frequency of VEGFR3+ and Lyve1+ cells in the SVF of the SAT and VAT in obesity

To quantify and further characterise lymphatic endothelial cells (LECs) in the human SAT and VAT, SVF was obtained from fresh tissues and analysed by flow cytometry for VEGFR3, Lyve1 and CD45 expression following the gating strategy illustrated in Figure S2. Lyve1+ and VEGFR3+ cells were detected and heterogeneous for CD45 in all groups, confirming confocal microscopy data. VEGFR3+ cells were virtually all Lyve1+, whereas the Lyve1+ population was heterogeneous regarding VEGFR3 expression (Fig. 3A-D).

**Figure 3.**
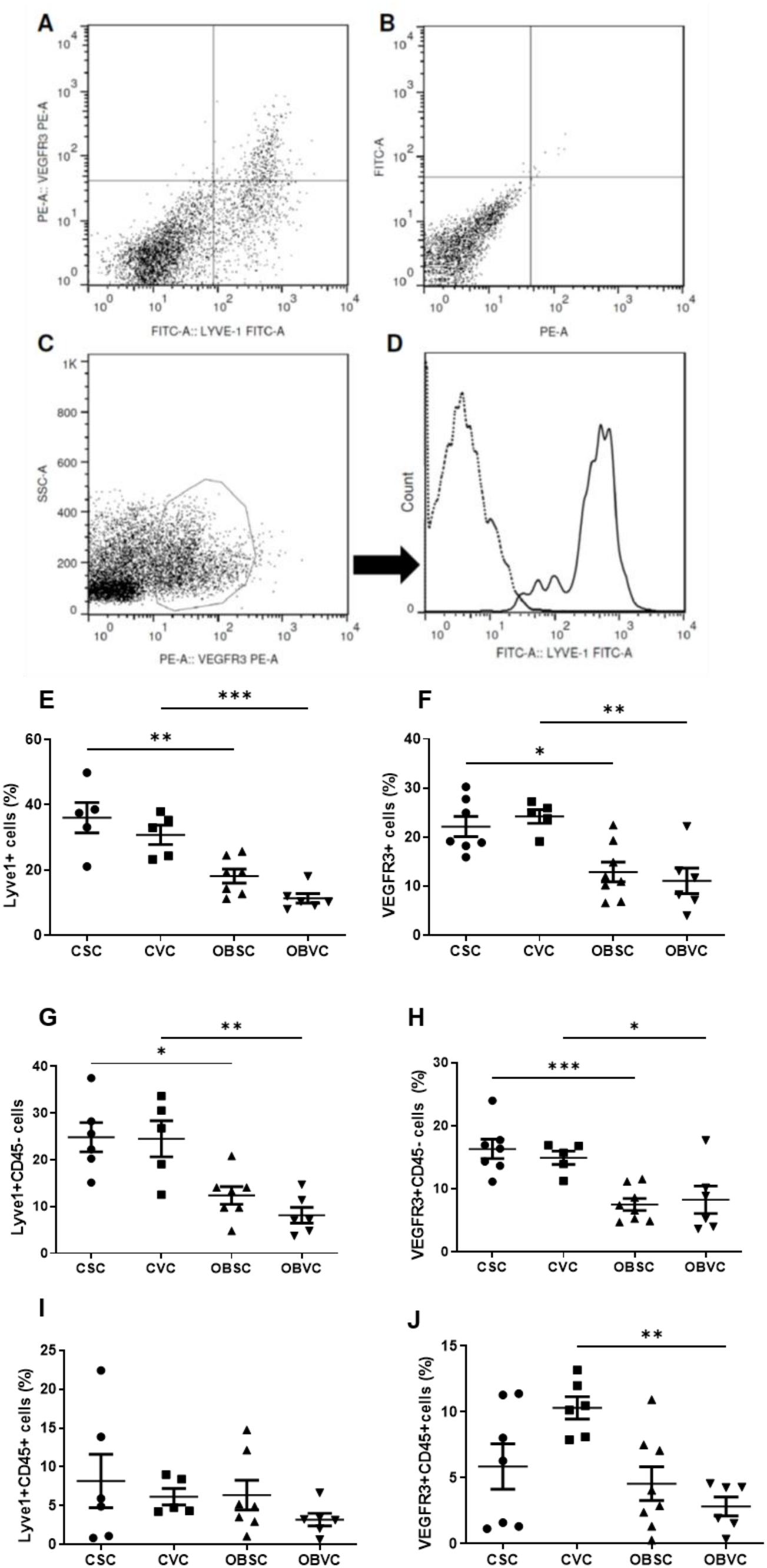
Lyve1+ and VEGFR3+ cell populations in the stromal-vascular fraction of visceral and subcutaneous adipose tissue. (A) Dot plot showing Lyve1 and VEGFR3 expression. (B) Negative control for the respective fluorochromes. (C) Dot plot showing the VEGFR3+ gate. (D) Histogram of Lyve1 expression in the VEGFR3+ population (solid line); the dotted line shows the negative control. (E–J) Percentage of Lyve1+ (E), VEGFR3+ (F), Lyve1+CD45− (G), VEGFR3+CD45− (H), Lyve1+CD45+ (I) and VEGFR3+CD45+ (J) cells in the SVF of the SAT from control patients (CSC) and patients with obesity (OBSC), and of the VAT from these patients (CVC and OBVC, respectively). Bars show mean ± standard deviation. *p<0.05; **p<0.01; ***p<0.001 (one-way ANOVA with Tukey’s multiple comparisons test). Adjusted p values are listed in Table S5.

Quantitative analysis revealed significant differences between patients with obesity and controls (Fig. 3E-J). The percentage of Lyve1+ (Fig. 3E) and VEGFR3+ (Fig. 3F), as well as of Lyve1+CD45− (Fig. 3G) and VEGFR3+CD45− (Fig. 3H), were decreased in both the SAT and the VAT of patients with obesity (Table 3). Within the CD45+ compartment, VEGFR3+CD45+ cells were significantly diminished in the VAT of patients with obesity (Fig. 3J), whereas the reduction of Lyve1+CD45+ was not statistically different (Fig. 3I). Population frequencies and global p values are described in Table 3 and adjusted p values for multiple comparisons in Table S5. Although lymphatic vascular cells were barely found in the SAT by confocal microscopy, the percentage of cells with a LEC phenotype was also reduced in obesity.

**Table 3.** Cell population frequencies in SAT and VAT from individuals with and without obesity.

| **População** | **CSC** | **CVC** | **OBSC** | **OBVC** |
|---|---|---|---|---|
| **Lyve1+**<br>*p<0.0001\*\*\*\** | 36.0 ± 10.4<br>n=5 | 30.8 ± 6.6<br>n=5 | 18.2 ± 5.6<br>n=5 | 11.3 ± 3.6<br>n=6 |
| **VEGFR3+**<br>*p=0.0004\*\*\** | 22.2 ± 5.41<br>n=7 | 24.2 ± 3.1<br>n=5 | 12.9 ± 5.7<br>n=8 | 11,1 ± 6.4<br>n=6 |
| **Lyve1+CD45-**<br>*p=0.0003\*\*\** | 24.8 ± 7.7<br>n=6 | 24.5 ± 8.6<br>n=5 | 12.4 ± 5.0<br>n=7 | 8.1 ± 4.2<br>n=6 |
| **Lyve1+CD45+**<br>*p=0.4480(ns)* | 8.2 ± 8.4<br>n=6 | 6.2 ± 2.3<br>n=5 | 6.4 ± 5.0<br>n=7 | 3.2 ± 2.0<br>n=6 |
| **VEGFR3+CD45-**<br>*p=0.0003\*\*\** | 16.3 ± 4.0<br>n=7 | 14.9 ± 2.4<br>n=5 | 7.5 ± 2.7<br>n=8 | 8.2 ± 5.3<br>n=6 |
| **VEGFR3+CD45+**<br>*p=0.0049\*\** | 5.9 ± 4.9<br>n=7 | 10.3 ± 2.0<br>n=6 | 4.6 ± 3.6<br>n=8 | 2.8 ± 1.8<br>n=6 |

Average ± Standard deviation; n = number of analysed samples; CSC = subcutaneous adipose tissue from control group; CVC = visceral adipose tissue from control group; OBSC = subcutaneous adipose tissue from obesity group; OBVC = visceral adipose tissue from obesity group; p = global p value for statistical significance using one-way ANOVA across the four groups; adjusted p values from pairwise comparisons from Tukey’s test are marked with asterisks in Figure 3 and described in Table S5

### Vascular wall–resident cell populations with mesenchymal stem cell potential comprise Lyve1+ and VEGFR3+ cells

In the CD45− fraction (SVF) of human SAT, three blood vessel wall populations have been characterised on the basis of CD31, CD34 and CD146 expression: pericytes (CD34−CD146+CD31−), adventitial cells (CD34+CD146-) and endothelial cells (CD31+) which also co-express CD34 and CD146 (17, 18). Using such strategy, these populations were identified in the SAT and the VAT of both groups (Fig. 4).

**Figure 4.**
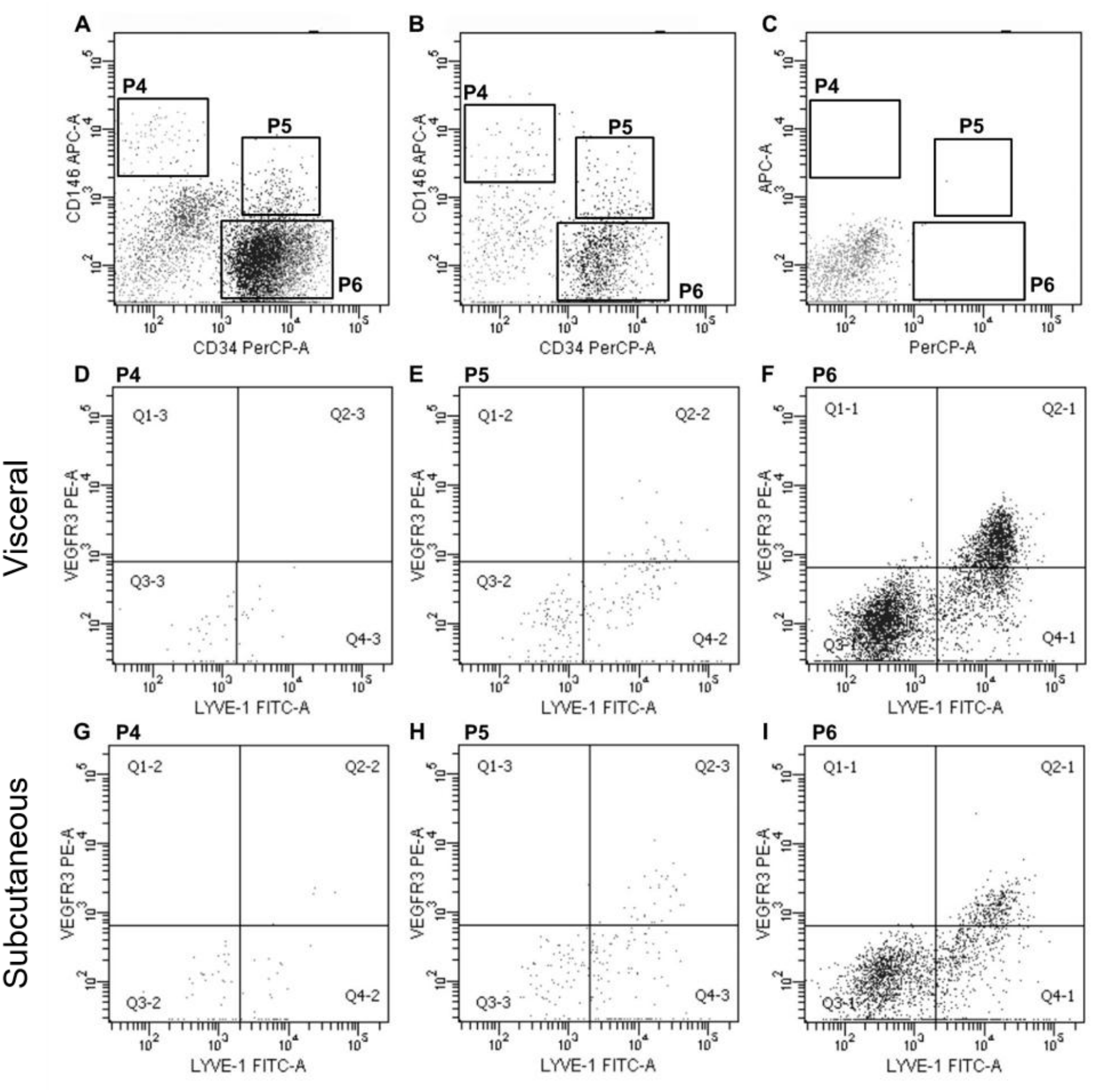
Strategy for the identification of vascular wall cell populations in the adipose tissue stromal-vascular fraction. Representative dot plots showing CD34 and CD146 expression in the CD45− population of visceral (A) and subcutaneous (B) adipose tissue. CD34−CD146+ (P4), CD34+CD146+ (P5) and CD34+CD146− (P6) events were selected. (C) Dot plot showing the negative control. (D–I) Dot plots showing Lyve1 and VEGFR3 expression within the CD34−CD146+ (P4; D, G), CD34+CD146+ (P5; E, H) and CD34+CD146− (P6; F, I) gates in visceral (D–F) and subcutaneous (G–I) adipose tissue. Representative images from 4 control patients and 4 patients with obesity.

Because the aim of these analyses was phenotypic identification and sample number was not sufficient for group comparison, data from both groups were pooled. The expression profile of Lyve1 and VEGFR3 across the different populations did not differ when comparing SAT and VAT of either group (Fig. 4). The pericyte (Fig. 4D, G), endothelial (Fig. 4E, H) and adventitial (Fig. 4F, I) populations were all heterogeneous for Lyve1 and VEGFR3, presenting varying percentages (Table 4). CD31 expression was confirmed in the CD146+CD34+ cells, and endothelial cells were analysed based on the presence of this marker.

**Table 4.** Lyve1+VEGFR3+ and Lyve1+VEGFR3- frequencies within the non-haematopoietic compartment of the SVF from human AT.

| **Population** | **Lyve+VEGFR3+** | **Lyve+VEGFR3-** |
|---|---|---|
| **CD146+CD34- (pericytes)** | 7,4 ± 4,8 | 13,6 ± 10,6 |
| **CD146-CD34+ (adventitial)** | 11,0 ± 5,6 | 7,0 ± 5,7 |
| **CD31+ (endothelial)** | 7,8 ± 6,1 | 9,9 ± 7,1 |

Mean ± Standard deviation; n = 4 control and 4 patients with obesity

When CD34, CD146 and CD31 expression was assessed in the CD45−Lyve1+ and CD45−VEGFR3+ populations, most cells were found to be CD34+, with a smaller fraction expressing CD31 and only rare cells displaying the pericyte phenotype, i.e., CD146+CD34− (Fig. 5 and Table 5), in both patient groups.

**Figure 5.**
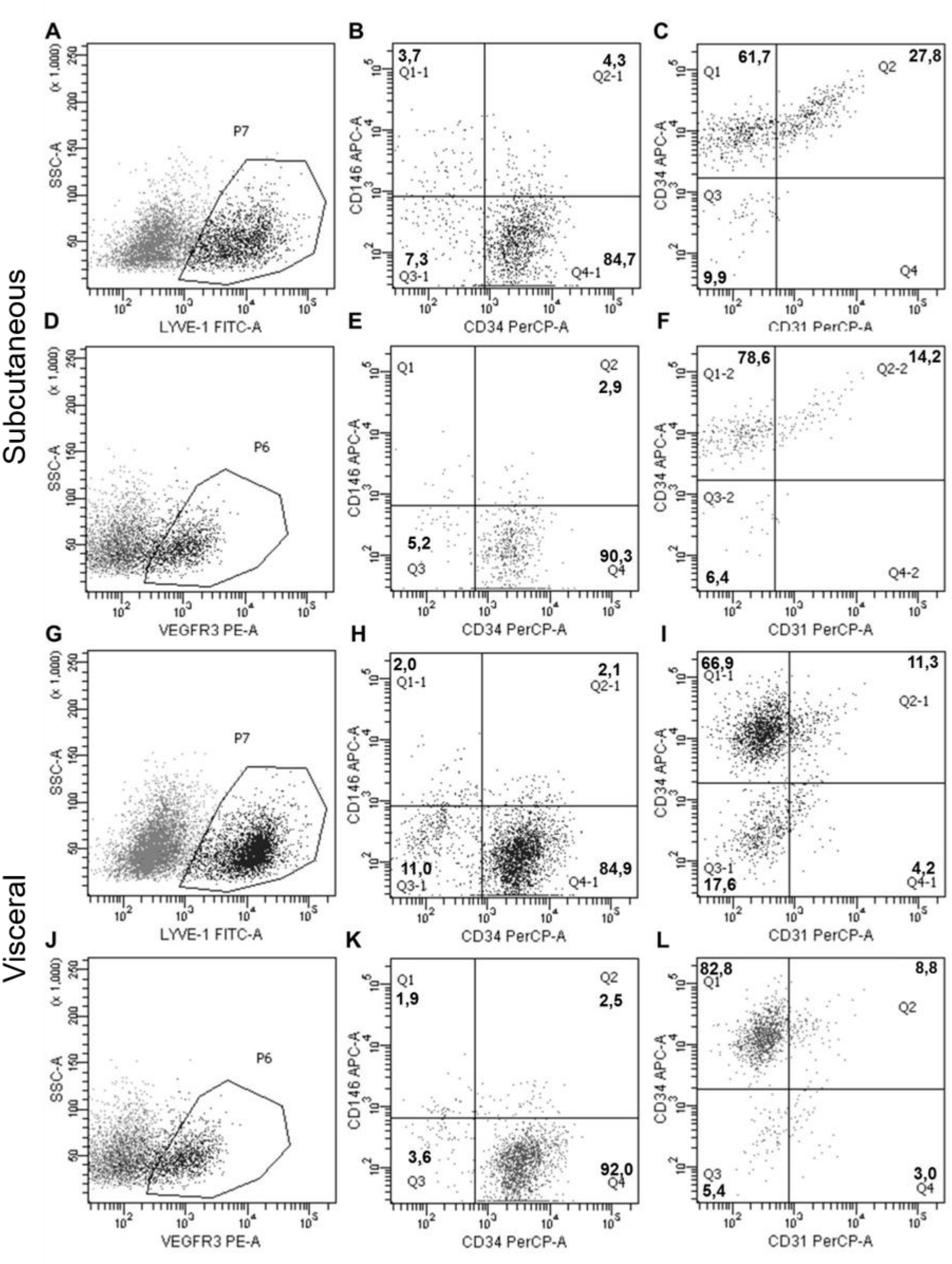
Phenotypic characterisation of Lyve1+ and VEGFR3+ cells in the adipose tissue stromal-vascular fraction. Dot plots showing Lyve1+ (A, G) and VEGFR3+ (D, J) events from the SAT (A–F) and the VAT (G–L), analysed for the expression of CD34 versus CD146 (B, E, H, K) and of CD34 versus CD31 (C, F, I, L). Numbers in the quadrants represent the percentage within the gated population. Representative dot plots.

**Table 5.** Frequency of cells with pericyte, endothelial and adventitial cell phenotypes within the non-haematopoietic Lyve1+VEGFR3+ and Lyve1+VEGFR3− populations of the adipose tissue SVF.

| **Population** | **CD146+CD34+<br>(pericyte)** | **CD31+<br>(endothelial)** | **CD146-CD34+<br>(adventitial)** |
|---|---|---|---|
| **Lyve+VEGFR3+** | 4,2 ± 3,7<br>(n= 15) | 24,7 ± 8,8<br>(n= 11) | 64,4 ± 21,6<br>(n= 17) |
| **Lyve+VEGFR3-** | 7,3 ± 5,4<br>(n= 17) | 31,3 ± 14,4<br>(n= 11) | 51,1 ± 26,3<br>(n= 16) |

Mean ± Standard deviation; n = total number of pooled samples

Taken together, these results suggest that populations with ASC potential, previously characterised as CD146+CD34− and CD146−CD34+ (17, 18), contain cells with a LEC phenotype. These, in turn, were heterogeneous with respect to CD31 expression, as expected (19), but, notably, were predominantly CD34+CD31−.

### Adipose-derived haematopoietic Lyve1+ and VEGFR3+ cells express CD14

Aiming to further characterise Lyve1 and VEGFR3 expression in the CD45+ subpopulation, SAT and VAT samples were also labelled with CD14. Most Lyve1+VEGFR3+ cells from SAT and VAT were found to express CD14, whereas Lyve1+VEGFR3− cells were more heterogeneous. CD14 expression in this population ranged from 30 to 70% (Fig. 6). The number of samples analysed was not sufficient to assess differences between groups, but the data suggest that VEGFR3+ and Lyve1+ cells in the CD45+ compartment belong to the monocyte/macrophage lineage.

**Figure 6.**
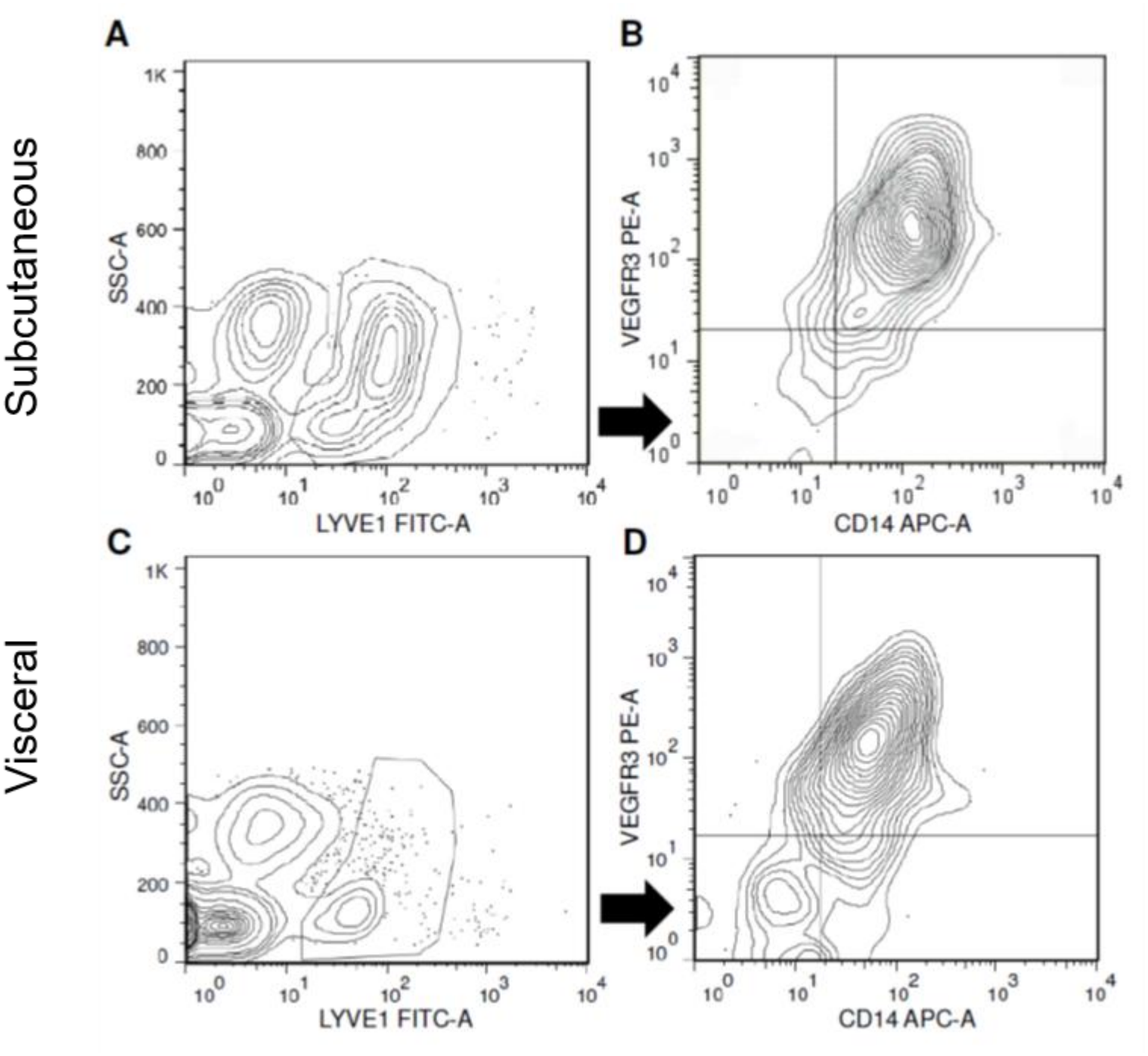
Gating strategy for the analysis of haematopoietic Lyve1+ and VEGFR3+ cells in the subcutaneous and visceral adipose tissue of patients with and without obesity. Representative contour plots showing Lyve1 expression in CD45+ cells of the SAT (A) and the VAT (C), and VEGFR3 and CD14 expression in Lyve1+ cells of the SAT (B) and the VAT (D). Representative plots from 3 patients with obesity and 2 control patients.

### VEGF-C expression in the SAT and VAT depots in obesity

The expression of VEGF-C, a key growth factor for lymphangiogenesis (20), was investigated in the SAT and VAT of both groups. Immunohistochemistry revealed VEGF-C expression in cells with macrophage morphology, in blood vessel wall cells and in adipocytes, both in the SAT (Figs. 7A, C) and VAT (Figs. 7B, D) of all groups. Since altered lymphatic vessel morphology can reflect changes in VEGF-C signalling (20), VEGF-C levels were further assessed by semi-quantitative analysis of immunoblots of SAT and VAT lysates from 6 controls and 11 patients with obesity (Fig. 7E-F). Mean VEGF-C expression was 3.03 ± 1.39 (CSC), 2.48 ± 1.40 (CVC), 2.64 ± 1.21 (OBSC) and 1.91 ± 1.09 (OBVC; mean ± SD), with no significant difference among groups (one-way ANOVA, F(3,30)=1.24, p=0.314; Tukey’s multiple comparisons test, all p>0.05) (Fig. 7G). Thus, the marked reduction of the lymphatic vascular network in the VAT of patients with obesity was not accompanied by any increase in tissue VEGF-C — a pattern consistent with an insufficient lymphangiogenic response rather than compensatory lymphangiogenesis.

**Figure 7.**
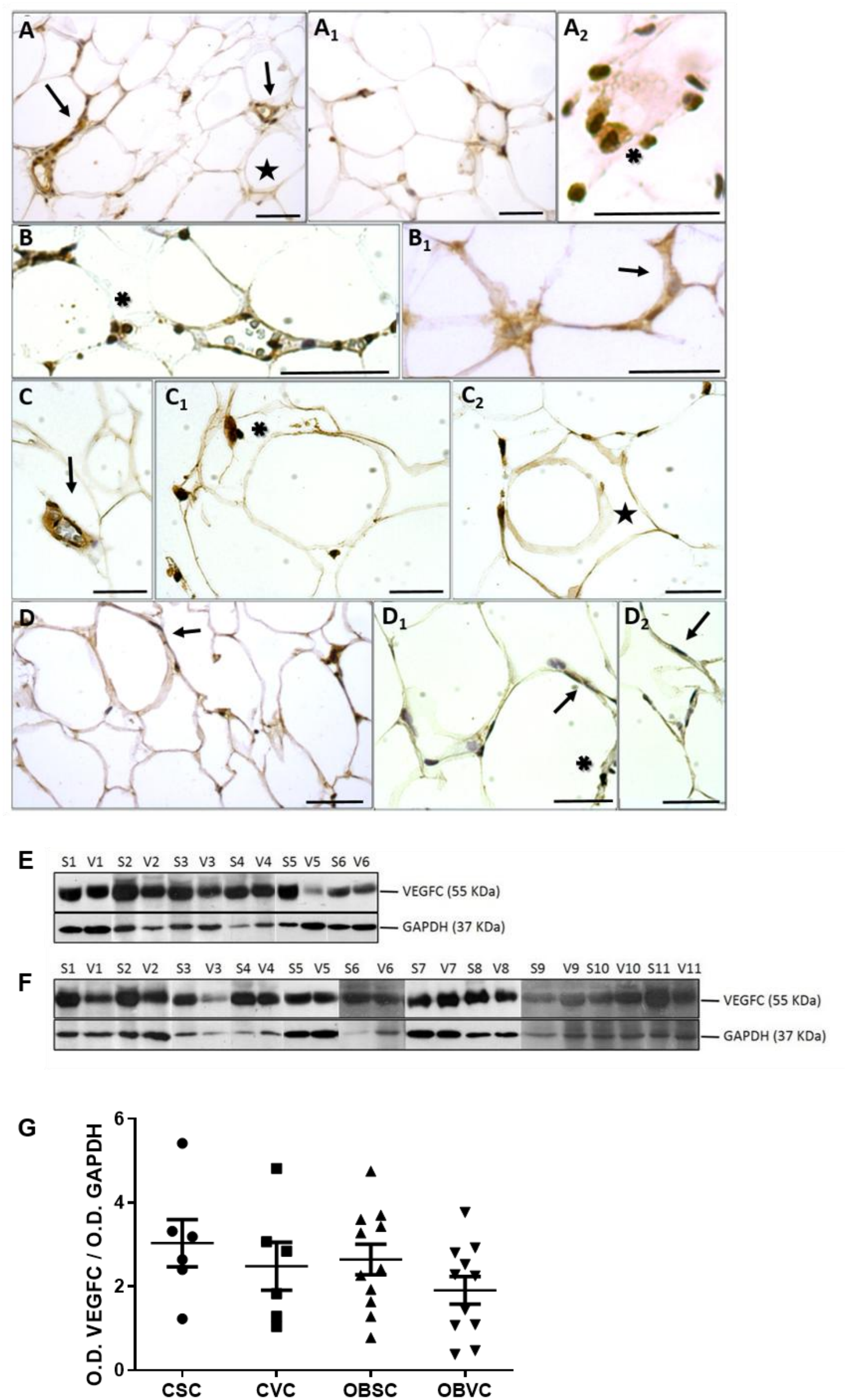
VEGF-C expression in adipose tissue. Immunohistochemistry (A-D) and immunoblotting (E-G). Micrographs show cells with vascular morphology (arrow), haematopoietic cells (asterisk) and adipocytes (star) in the SAT (A, C) and the VAT (B, D) of control patients (A–B) and patients with obesity (C–D). Representative images from 3 individuals per group. Scale bars = 200 µm (B); 100 µm (A, A1, A2, B1, D); 50 µm (C, C1, C2, D1, D2). Immunoblots of SAT and VAT lysates from control patients (E) and patients with obesity (F). Each lane represents one sample (S=SAT, V=VAT), and each patient is identified by a number. Densitometric measurements of VEGF-C normalised to GAPDH. Bars show mean ± standard deviation; no significant differences among groups (one-way ANOVA, p=0.314). CSC = control SAT; CVC = control VAT; OBSC = obesity SAT; OBVC = obesity VAT. S = SAT; V = VAT. Control, n = 6; obesity, n = 11.

## Discussion

In the present work, we investigated the lymphatic vasculature of subcutaneous (S-) and visceral (V-) adipose tissue (AT) in obesity. We show that the VAT of patients with obesity (BMI > 35 vs. 19<BMI<30) displays rarefaction of the lymphatic vascular network, with reduced vessel area, branching and blunt-ended capillaries, a marked shift towards vessels of smaller calibre, and reduced frequencies of CD45−Lyve1+ and CD45-VEGFR3+ cells in the stromal-vascular fraction, without corresponding variations in tissue VEGF-C. Together, these findings provide the first structural evidence of alterations of the lymphatic vascular network within the parenchyma of human AT in obesity, extending our previous characterisation of the lymphatic vasculature of human adipose depots (12).

In accordance with that work, lymphatic vessels were rarely found in the SAT parenchyma of control and obesity groups, whereas the adjacent dermis was consistently positive, serving as internal control. This dichotomy mirrors the recently characterised rich human dermal lymphatic network (21) and is consistent with functional evidence of sparse lymphatic drainage of human subcutaneous AT (22). In contrast, blunt-ended capillaries converging into larger vessels with typical lymphatic morphology were identified in control VAT (23, 12), and it was in this depot that the obesity-associated alterations were concentrated.

In addition, the reduced frequency of cells with a LEC phenotype in the SVF provides orthogonal, dissociation-based evidence of lymphatic rarefaction, in line with single-cell surveys of human AT (24,25). It should be pointed out that frequencies within the total SVF are not directly comparable to proportions within the endothelial compartment reported in such datasets (7).

Notably, our finding of lymphatic rarefaction within the VAT parenchyma is not at odds with the hyperbranched, leaky mesenteric collecting lymphatics recently described mice and humans with obesity (11), since these observations concern distinct compartments — the intraparenchymal lymphatic plexus versus mesenteric collecting vessels — reinforcing the depot and vessel-type-specific lymphatic defects increasingly recognised in obesity (26,27).

The reduced calibre of lymphatic vessels observed here — quantified as a lower median calibre class per patient — resembles the vessel hypoplasia of primary lymphatic disorders (28, 29), which is rarely described in acquired dysfunction. In obesity, inflammatory cytokines impair lymphatic junctional integrity, permeability and contractile function (30), inhibition of inflammation and iNOS restores lymphatic function in obese mice (31), and obesity itself, rather than high-fat feeding per se, impairs lymphatic function (32). Tissue inflammation may thus underlie both the rarefaction and the focal vessel enlargement observed in the VAT in obesity.

A causal relationship between lymphatic dysfunction and visceral adiposity has gained support in the past decade. Genetic prevention of lacteal chylomicron uptake renders mice resistant to diet-induced obesity (33,34), restoration of lymphatic function rescues obesity in Prox1-haploinsufficient mice (9,10), and lymph-targeted COX-2 inhibition reverses mesenteric lymphatic dysfunction, visceral adiposity and insulin resistance (11). In this context, the rarefaction of the VAT lymphatic network described here may both result from and contribute to visceral AT expansion and its metabolic consequences.

Lyve1+ cells with fibroblastoid morphology were observed between adipocytes and in perivascular locations, frequently co-expressing CD45 in both our previous work (12) and the current study. Moreover, most Lyve1+VEGFR3+CD45+ cells expressed CD14, indicating a monocyte/macrophage identity. These features correspond closely to the Lyve1+ perivascular tissue-resident macrophages formalised in recent years (35–37) and to the septal Lyve1+ macrophages recently shown to instruct adipocyte stem cell fate and govern AT expansion — a population also identified in human AT (38). In our data, the frequency of Lyve1+CD45+ cells did not differ significantly between groups, whereas VEGFR3+CD45+ cells were markedly reduced in the VAT of patients with obesity (adjusted p=0.0039). This pattern suggests that obesity may not simply contract the resident Lyve1+ macrophage compartment but rather alter its composition, with a selective loss of its VEGFR3+ subset — in line with the remodelling of resident AT macrophage populations described in obesity (39). Importantly, the reduction of cells with a LEC phenotype rests on the CD45− gated analyses and is therefore independent of these changes in the haematopoietic compartment. Whether obesity alters the phenotype or function of Lyve-1+ macrophages in human AT warrants dedicated investigation.

Interestingly, most CD45−Lyve1+ and CD45−VEGFR3+ cells were CD34+CD31−, a phenotype incompatible with mature lymphatic endothelium and consistent instead with an adventitial stromal origin (17, 18). Adventitial and adipose stem and progenitor cells are now well delineated in human AT at single-cell resolution (24,25) and reside in septal niches alongside Lyve1+ macrophages (38). Our data raise the possibility that AT stromal progenitors expressing lymphatic markers participate in lymphatic remodelling in obesity.

VEGF-C signalling is double-edged: required for lymphatic development and maintenance (40, 20), it is nonetheless deleterious in excess — its scavenging protects mice from obesity-induced insulin resistance (41) and it drives the pathological remodelling of mesenteric lymphatics in obesity (11). Here, VEGF-C was detected in cells of endothelial and haematopoietic morphology and in adipocytes of both groups, with no differences by immunoblotting — in apparent contrast with the elevated circulating VEGF-C reported in overweight and obesity (42). This absence of a local increase despite marked lymphatic rarefaction suggests an insufficient lymphangiogenic response rather than compensatory lymphangiogenesis. Importantly, obesity-induced lymphatic dysfunction was reversible with weight loss and attenuated by exercise in mice (43,44). Whether human VAT rarefaction is likewise reversible remains an open and clinically relevant question, beyond the reach of our cross-sectional design and cohort restricted to classes II–III obesity.

Lymphatic remodelling is, moreover, dynamic: an initial compensatory dilation of lymphatic vessels — driven by blood vascular dysfunction, increased tissue pressure, macrophage-derived VEGF-C or hypoxia — may precede an insufficient lymphangiogenic response with LEC senescence and vessel loss, mirroring the postulated shift from lymphangiogenesis in early inflammation to reduced lymphatic function in chronic inflammation (30). Sustained inflammatory stimulation ultimately impairs lymphatic drainage (27): dysfunctional VAT lymphatics may leak lymph, enhance adipogenesis and exacerbate inflammation, hypoxia and macrophage infiltration, perpetuating the vicious cycle of AT inflammation in obesity.

Besides lymphatic vessels themselves, the surrounding stromal compartment also warrants attention. AT is an important source of MSCs with potential application in cell therapy, and there is therefore great interest in identifying these cells, the ASCs, in vivo (17). Using an established gating strategy for ASC-enriched populations (13, 18), Lyve1 and/or VEGFR3 expression was detected in populations with pericyte (CD146+CD34−), tunica adventitia (CD146−CD34+) and endothelial (CD31+) phenotypes — to our knowledge, a novel characterisation in the AT SVF. The frequency of cells with an LEC phenotype in these populations was around 10, 60 and 30%, respectively, but sample numbers did not allow quantitative comparison between groups. Functional assays of the differentiation potential of these subpopulations, particularly their lymphangiogenic activity, should follow: pro-lymphangiogenic populations would need to be considered when planning therapies in which lymphangiogenesis must be avoided (23), and could conversely be selected for research into therapies for primary and secondary lymphoedema (29).

## Conclusions

Obesity now affects more than one billion people worldwide (1), and the advent of highly effective weight-loss therapies has renewed the need to understand AT vascular biology during massive adipose tissue remodelling. Understanding lymphatic drainage, and the roles played by LECs across the distinct types and anatomical locations of adipose tissue in health and disease, is therefore a central task for the field — one to which the characterisation of alterations in the human VAT lymphatic network presented here provides a necessary foundation. The lymphatic vasculature of adipose tissue should also be considered in several conditions involving the adipose–lymphatic interface, including AT expansion in chronic lymphoedema (29), lipoedema, lipodystrophies and the biology of perivascular adipose tissue in cardiovascular disease — making its structural characterisation in human tissue a crucial prerequisite across all these settings (23).

## Declarations

### Ethics approval

This study was approved by the Research Ethics Committee of the Hospital Universitário Clementino Fraga Filho, Federal University of Rio de Janeiro (CAAE 36864514.8.0000.5257), and was conducted in accordance with the Declaration of Helsinki.

### Consent to participate

All participants provided written informed consent prior to inclusion.

### Consent for publication

Not applicable.

### Data Availability

The datasets used and/or analysed during the current study are available from the corresponding author on request.

## Authors’ contributions

PAGR, CMC, LGL and RB conceived and designed the study. PAGR, TPPD, CMC, LGL, CZV, FMSVG, CMT, WFS and AAPS collected the samples and performed the experiments. PAGR, CMC, LGL, CZV, FMSVG, WFS, CMT, ML and JAMD analysed and interpreted the data. PAGR drafted the manuscript. All authors read, revised and approved the final manuscript.

## Acknowledgments

We thank Professor Maria Isabel Doria Rossi for the invaluable contributions and scientific guidance that made this work possible. We thank Bruno Diaz Paredes for excellent support and scientific input for running and troubleshooting several Flow Cytometry experiments.

## References

1. NCD Risk Factor Collaboration (NCD-RisC). Worldwide trends in underweight and obesity from 1990 to 2022: a pooled analysis of 3663 population-representative studies with 222 million children, adolescents, and adults. Lancet. 2024;403(10431):1027–50. 10.1016/S0140-6736(23)02750-2

2. World Obesity Federation. World Obesity Atlas 2022. London: World Obesity Federation; 2022. https://www.worldobesity.org/resources/resource-library/world-obesity-atlas-2022. Accessed 27 Nov 2026.

3. Boutari C, Mantzoros CS. A 2022 update on the epidemiology of obesity and a call to action: as its twin COVID-19 pandemic appears to be receding, the obesity and dysmetabolism pandemic continues to rage on. Metabolism. 2022;133:155217. 10.1016/j.metabol.2022.155217

4. Okunogbe A, Nugent R, Spencer G, Powis J, Ralston J, Wilding J. Economic impacts of overweight and obesity: current and future estimates for 161 countries. BMJ Glob Health. 2022;7(9):e009773. 10.1136/bmjgh-2022-009773

5. Scheja L, Heeren J. The endocrine function of adipose tissues in health and cardiometabolic disease. Nat Rev Endocrinol. 2019;15(9):507–24. 10.1038/s41574-019-0230-6

6. Hausman GJ, Richardson RL. Adipose tissue angiogenesis. J Anim Sci. 2004;82(3):925-34. 10.2527/2004.823925x

7. Corvera S, Solivan-Rivera J, Yang Loureiro Z. Angiogenesis in adipose tissue and obesity. Angiogenesis. 2022;25(4):439–53. 10.1007/s10456-022-09848-3

8. Harvey NL, Srinivasan RS, Dillard ME, Johnson NC, Witte MH, Boyd K, et al. Lymphatic vascular defects promoted by Prox1 haploinsufficiency cause adult-onset obesity. Nat Genet. 2005;37(10):1072–81. 10.1038/ng1642

9. Escobedo N, Proulx ST, Karaman S, Dillard ME, Johnson N, Detmar M, et al. Restoration of lymphatic function rescues obesity in Prox1-haploinsufficient mice. JCI Insight. 2016;1(2):e85096. 10.1172/jci.insight.85096

10. Escobedo N, Oliver G. The lymphatic vasculature: its role in adipose metabolism and obesity. Cell Metab. 2017;26(4):598–609. 10.1016/j.cmet.2017.07.020

11. Cao E, Watt MJ, Nowell CJ, Quach T, Simpson JS, De Melo Ferreira V, et al. Mesenteric lymphatic dysfunction promotes insulin resistance and represents a potential treatment target in obesity. Nat Metab. 2021;3(9):1175–88. 10.1038/s42255-021-00457-w

12. Redondo PAG, Gubert F, Zaverucha-do-Valle C, Dutra TPP, Ayres-Silva JP, Fernandes N, et al. Lymphatic vessels in human adipose tissue. Cell Tissue Res. 2020;379(3):511–20. 10.1007/s00441-019-03108-5

13. Zimmerlin L, Donnenberg VS, Pfeifer ME, Meyer EM, Péault B, Rubin JP, et al. Stromal vascular progenitors in adult human adipose tissue. Cytometry A. 2010;77(1):22–30. 10.1002/cyto.a.20813

14. Donnenberg AD, Donnenberg VS. Rare-event analysis in flow cytometry. Clin Lab Med. 2007;27(3):627–52. 10.1016/j.cll.2007.05.013

15. Martinez-Santibañez G, Cho KW, Lumeng CN. Imaging white adipose tissue with confocal microscopy. Methods Enzymol. 2014;537:17–30. 10.1016/B978-0-12-411619-1.00002-1

16. Zudaire E, Gambardella L, Kurcz C, Vermeren S. A computational tool for quantitative analysis of vascular networks. PLoS One. 2011;6(11):e27385. 10.1371/journal.pone.0027385

17. Crisan M, Yap S, Casteilla L, Chen CW, Corselli M, Park TS, et al. A perivascular origin for mesenchymal stem cells in multiple human organs. Cell Stem Cell. 2008;3(3):301–13. 10.1016/j.stem.2008.07.003

18. Corselli M, Chen CW, Sun B, Yap S, Rubin JP, Péault B. The tunica adventitia of human arteries and veins as a source of mesenchymal stem cells. Stem Cells Dev. 2012;21(8):1299–308. 10.1089/scd.2011.0200

19. Podgrabinska S, Braun P, Velasco P, Kloos B, Pepper MS, Skobe M. Molecular characterization of lymphatic endothelial cells. Proc Natl Acad Sci U S A. 2002;99(25):16069–74. 10.1073/pnas.242401399

20. Rauniyar K, Jha SK, Jeltsch M. Biology of vascular endothelial growth factor C in the morphogenesis of lymphatic vessels. Front Bioeng Biotechnol. 2018;6:7. 10.3389/fbioe.2018.00007

21. Bauer A, Zambounis L, Kritikos I, Lütge A, Sabine A, Heron C, et al. Transcriptomics- and 3D imaging-based characterization of the lymphatic vasculature in human skin. J Exp Med. 2026;223(1):e20242353. 10.1084/jem.20242353

22. Arngrim N, Simonsen L, Holst JJ, Bülow J. Reduced adipose tissue lymphatic drainage of macromolecules in obese subjects: a possible link between obesity and local tissue inflammation? Int J Obes (Lond). 2013;37(5):748–50. 10.1038/ijo.2012.98

23. Oliver G, Alitalo K. The lymphatic vasculature: recent progress and paradigms. Annu Rev Cell Dev Biol. 2005;21:457–83. 10.1146/annurev.cellbio.21.012704.132338

24. Vijay J, Gauthier MF, Biswell RL, Louiselle DA, Johnston JJ, Cheung WA, et al. Single-cell analysis of human adipose tissue identifies depot- and disease-specific cell types. Nat Metab. 2020;2(1):97–109. 10.1038/s42255-019-0152-6

25. Emont MP, Jacobs C, Essene AL, Pant D, Tenen D, Colleluori G, et al. A single-cell atlas of human and mouse white adipose tissue. Nature. 2022;603(7903):926–33. 10.1038/s41586-022-04518-2

26. Zhu J, Wilding JPH, Hu J. Defective lymphatic vasculature in obesity. Obes Rev. 2025;26(8):e13922. 10.1111/obr.13922

27. De Nardo W, Chan AY, Porter CJH, Cao E, Trevaskis NL. Dysfunctional adipose tissue–lymphatic crosstalk in obesity. Nat Rev Endocrinol. 2026;22(7):416–32. 10.1038/s41574-026-01243-y

28. Brouillard P, Boon L, Vikkula M. Genetics of lymphatic anomalies. J Clin Invest. 2014;124(3):898–904. 10.1172/JCI71614

29. Mortimer PS, Rockson SG. New developments in clinical aspects of lymphatic disease. J Clin Invest. 2014;124(3):915–21. 10.1172/JCI71608

30. Kataru RP, Park HJ, Baik JE, Li C, Shin J, Mehrara BJ. Regulation of lymphatic function in obesity. Front Physiol. 2020;11:459. 10.3389/fphys.2020.00459

31. Torrisi JS, Hespe GE, Cuzzone DA, Savetsky IL, Nitti MD, Gardenier JC, et al. Inhibition of inflammation and iNOS improves lymphatic function in obesity. Sci Rep. 2016;6:19817. 10.1038/srep19817

32. García Nores GD, Cuzzone DA, Albano NJ, Hespe GE, Kataru RP, Torrisi JS, et al. Obesity but not high-fat diet impairs lymphatic function. Int J Obes (Lond). 2016;40(10):1582–90. 10.1038/ijo.2016.96

33. Bernier-Latmani J, Petrova TV. Intestinal lymphatic vasculature: structure, mechanisms and functions. Nat Rev Gastroenterol Hepatol. 2017;14(9):510–26. 10.1038/nrgastro.2017.79

34. Zhang F, Zarkada G, Han J, Li J, Dubrac A, Ola R, et al. Lacteal junction zippering protects against diet-induced obesity. Science. 2018;361(6402):599–603. 10.1126/science.aap9331

35. Lim HY, Lim SY, Tan CK, Thiam CH, Goh CC, Carbajo D, et al. Hyaluronan receptor LYVE-1-expressing macrophages maintain arterial tone through hyaluronan-mediated regulation of smooth muscle cell collagen. Immunity. 2018;49(2):326–41.e7. 10.1016/j.immuni.2018.06.008

36. Chakarov S, Lim HY, Tan L, Lim SY, See P, Lum J, et al. Two distinct interstitial macrophage populations coexist across tissues in specific subtissular niches. Science. 2019;363(6432):eaau0964. 10.1126/science.aau0964

37. Silva HM, Báfica A, Rodrigues-Luiz GF, Chi J, Santos PDA, Reis BS, et al. Vasculature-associated fat macrophages readily adapt to inflammatory and metabolic challenges. J Exp Med. 2019;216(4):786–806. 10.1084/jem.20181049

38. Yu X, Hu Y, Lim HY, Li Z, Jaitin DA, Yang K, et al. Septal LYVE1+ macrophages control adipocyte stem cell adipogenic potential. Science. 2025;389(6763):eadg1128. 10.1126/science.adg1128

39. Chakarov S, Blériot C, Ginhoux F. Role of adipose tissue macrophages in obesity-related disorders. J Exp Med. 2022;219(7):e20211948. 10.1084/jem.20211948

40. Wirzenius M, Tammela T, Uutela M, He Y, Odorisio T, Zambruno G, et al. Distinct vascular endothelial growth factor signals for lymphatic vessel enlargement and sprouting. J Exp Med. 2007;204(6):1431–40. 10.1084/jem.20062642

41. Karaman S, Hollmén M, Robciuc MR, Alitalo A, Nurmi H, Morf B, et al. Blockade of VEGF-C and VEGF-D modulates adipose tissue inflammation and improves metabolic parameters under high-fat diet. Mol Metab. 2015;4(2):93–105. 10.1016/j.molmet.2014.11.006

42. Wada H, Ura S, Kitaoka S, Satoh-Asahara N, Horie T, Ono K, et al. Distinct characteristics of circulating vascular endothelial growth factor-A and C levels in human subjects. PLoS One. 2011;6(12):e29351. 10.1371/journal.pone.0029351

43. Nitti MD, Hespe GE, Kataru RP, García Nores GD, Savetsky IL, Torrisi JS, et al. Obesity-induced lymphatic dysfunction is reversible with weight loss. J Physiol. 2016;594(23):7073–87. 10.1113/JP273061

44. Hespe GE, Kataru RP, Savetsky IL, García Nores GD, Torrisi JS, Nitti MD, et al. Exercise training improves obesity-related lymphatic dysfunction. J Physiol. 2016;594(15):4267–82. 10.1113/JP271757

