## Supplemental Information for "Low Lyve1+ and VEGFR3+ cell frequencies and altered lymphatic vessel morphology in visceral adipose tissue of patients with obesity"

### Online Resource

### Methods

#### Patients

Exclusion criteria for both groups were clinically significant systemic disease (hepatic, neurological or neoplastic), acute cardiovascular events in the previous 6 months, mental or psychological conditions precluding understanding of the study, previous bariatric surgery, and significant infectious or inflammatory intercurrences. Patients with hypertension and/or diabetes were additionally excluded from the control group, and patients with comorbidities other than those of the metabolic syndrome from the obesity group. The control group comprised patients with normal weight or overweight, owing to the scarcity of eligible surgical patients without overweight, and the obesity group was restricted to class II–III obesity (BMI above 35 $kg/m^2$). The resulting interval between groups (BMI 30–35 $kg/m^2$) was intentional, providing a clear separation and minimising phenotypic overlap between the control and obesity groups.

**Table S1**. Primary antibodies used for confocal microscopy and immunoblotting

| Antigen | Supplier | Host species |
| --- | --- | --- |
| CD31 | Dako | Mouse |
| Lyve1 | Novus | Rabbit |
| Lyve1 | R&D | Rabbit |
| Podoplanin | Dako | Mouse |
| VEGFC | R&D | Goat |
| VEGFR3 | Milipore | Mouse |
| VEGFR3 | Santa Cruz | Rabbit |
| VEGFR3 | R&D | Goat |

**Table S2**. Fluorochrome-conjugated secondary antibodies used in confocal microscopy

| Description | Supplier | Fluorochrome |
| --- | --- | --- |
| goat anti-mouse | Jackson ImmunoResearch | Alexa488 / Cy3 |
| goat anti-rabbit | Jackson ImmunoResearch | Alexa488 / Cy3 |
| donkey anti-mouse | Invitrogen | Alexa488 / Cy3 |
| donkey anti-rabbit | Invitrogen | Alexa488 / Cy3 |
| donkey anti-goat | Invitrogen | Alexa488 / Cy3 |

**Table S3.** Fluorochrome-conjugated antibodies used for immunophenotyping

| Antigen | Clone | Supplier | Fluorochrome |
| --- | --- | --- | --- |
| CD146 | P1H12 | BD | Alexa 488 / PE |
| CD14 | M5E2 | BD | FITC / PE |
| CD31 | M89D3 | BD | Alexa 488 / PE |
| CD31 | CB31 | Novus Biologicals | PERCP |
| CD34 | 8G12 | BD | PERCP / APC |
| CD45 | 2D1 | BD | FITC / PE / PERCP / APC-H7 / APC-Cy7 / Alexa 700 |
| Lyve1 | Rabbit Polyclonal | Novus Biologicals | Dylight 488 / PE |
| VEGFR3 | 54733 | R&D | PE / APC |
| Isotipo | Mouse IgG1 | BD | FITC / PE / PERCP |

**Table S4.** Secondary antibodies used for immunoblotting

| Description | Supplier | Conjugation |
| --- | --- | --- |
| donkey anti-mouse | Amersham Biosciences GE | Peroxidase |
| donkey anti-rabbit | Amersham Biosciences GE | Peroxidase |
| donkey anti-goat | Jackson ImmunoResearch | Peroxidase |

### Results

**Table S5.** Adjusted p values from one-way ANOVA followed by Tukey's multiple comparisons test (GraphPad Prism 11.1). *$p<0.05$, **$p<0.01$, ***$p<0.001$. CSC/CVC, control subcutaneous/visceral adipose tissue; OBSC/OBVC, obesity subcutaneous/visceral adipose tissue

| Cell population | CSC x OBSC | CVC x OBVC |
| --- | --- | --- |
| **Lyve1+** | 0.0012** | 0.0007*** |
| **VEGFR3+** | 0.0157* | 0.0031** |
| **Lyve1+/VEGFR3+** | 0.0731 | 0.0649 |
| **Lyve1+/VEGFR3-** | 0.9481 | 0.6791 |
| **Lyve1+/CD45-** | 0.0118* | 0.0023** |
| **Lyve1+/CD45+** | 0.9250 | 0.7900 |
| **VEGFR3+/CD45-** | 0.0009*** | 0.0377* |
| **VEGFR3+/CD45+** | 0.8727 | 0.0039** |

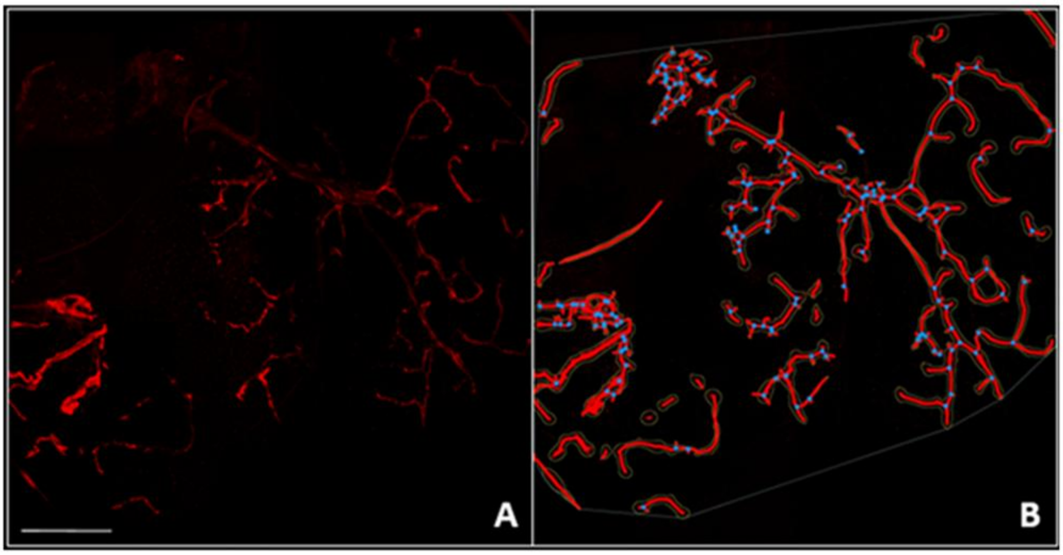


**Figure S1. Morphometry of lymphatic vessels in visceral adipose tissue.** (A–B) Three-dimensional reconstruction of VAT projections from a control patient (A) and the corresponding morphometric analysis with the AngioTool software (B). Blue dots (B) indicate vessel bifurcation points. Lyve1+ lymphatic vessels (red). Scale bar = 1 mm.

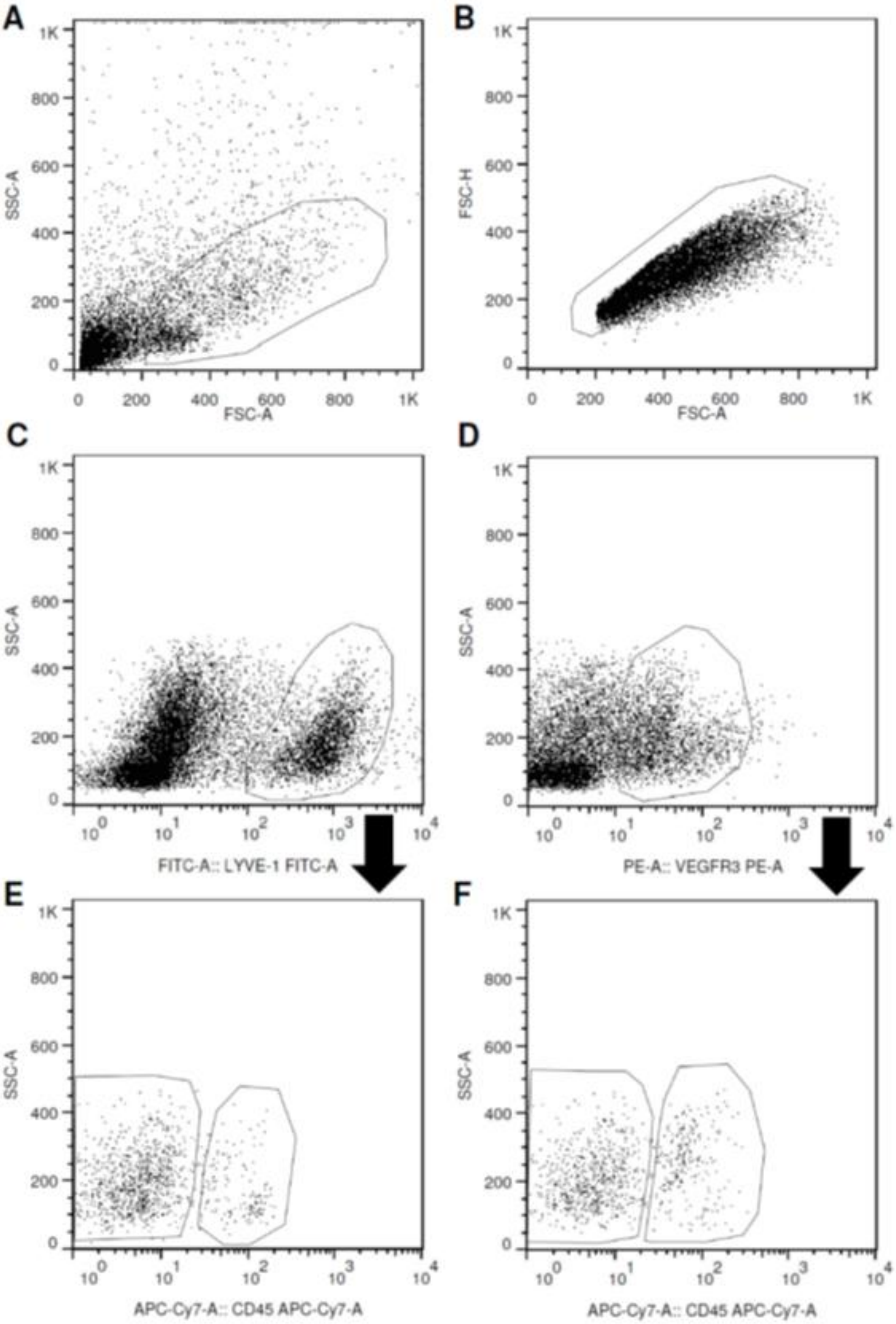



**Figure S2. Gating strategy for flow cytometric analysis of Lyve1+ and VEGFR3+ populations in the stromal-vascular fraction of visceral and subcutaneous adipose tissue.** (A) Dot plot showing cell distribution by FSC and SSC. (B) Dot plot showing the FSC-A versus FSC-H distribution used for doublet exclusion. (C–D) Dot plots showing the gates for Lyve1+ (C) and VEGFR3+ (D) events. (E–F) Dot plots indicating the CD45+ and CD45− gates within the Lyve1+ (E) and VEGFR3+ (F) populations.
